# The Conversation: Bidirectional Signaling Between Plants and Microbes under Environmental Stress

**DOI:** 10.64898/2026.12.09.772645

**Authors:** Lydia Hamek, Théo Perche, Juan Manuel Peralta, Bethel D. Tadesse, Antonina Rita Limongi, Amandine Achard, Christine Oger-Desfeux, Vanessa Castro-Rodríguez, Mayuri Sadoine

**Affiliations:** Université de Lyon, UMR-CNRS 5240, INSA Lyon, Université Claude Bernard Lyon 1, CNRS, Lyon, France; Université de Lyon, PRABI-AMSB, FR3728 Bio-Environnement et Santé, Université Claude Bernard Lyon 1, Villeurbanne, France; Department of Biotechnology, University of Verona, Verona, Italy; Departamento de Biología Molecular y Bioquímica, Facultad de Ciencias, Universidad de Málaga, Málaga, Spain

**Author notes:** equal contribution (Lydia Hamek, Théo Perche).

**Keywords:** environmental stress, genetically encoded biosensors, microbial behavior, plant-microbe interactions, transcriptomics

## Abstract

Plants and associated microorganisms exchange signals that regulate colonization, immunity, nutrient acquisition, and adaptation to environmental stress. These interactions involve interconnected metabolic, hormonal, electrical, nutritional, redox and ionic regulatory pathways that depend on environmental conditions and the physiological states of both partners. Here, we review how plant-derived cues influence microbial sensing and behavioral transitions including chemotaxis, motility, attachment, and biofilm formation, and how microorganisms reciprocally modulate plant development and defense. Particular emphasis is placed on calcium-associated signaling, redox regulation, and stress-dependent microbiome recruitment. We independently reanalyze four publicly available transcriptomic datasets to investigate context-specific responses associated with plant-microbe interactions and environmental stress. These analyses reveal context-dependent changes in nutrient metabolism, stress responses, microbial motility, and plant immunity, highlighting candidate processes potentially involved in bidirectional signaling. We discuss how integrating comparative transcriptomics with genetically encoded biosensors, live imaging, and controlled perturbations could distinguish reciprocal signaling from parallel adaptive responses. Together, these approaches provide a framework for understanding and engineering resilient plant-microbiome interactions.

## I. Introduction

The plant microbiome encompasses diverse microorganisms associated with the rhizosphere, phyllosphere, and endosphere where they contribute to nutrient acquisition, development, immunity, and stress adaptation (Berendsen *et al*., 2012; Hardoim *et al*., 2015; Sohrabi *et al*., 2023). Combining established mechanisms with comparative transcriptomics, we present plant-microbe interactions as a dynamic feedback system in which environmental perturbations modify plant-derived signals, microorganisms integrate these cues through intracellular regulatory networks, and behavioral changes reshape plant physiology and microbial function (**Fig. 1a**; **Table 1**).

**Figure 1.**
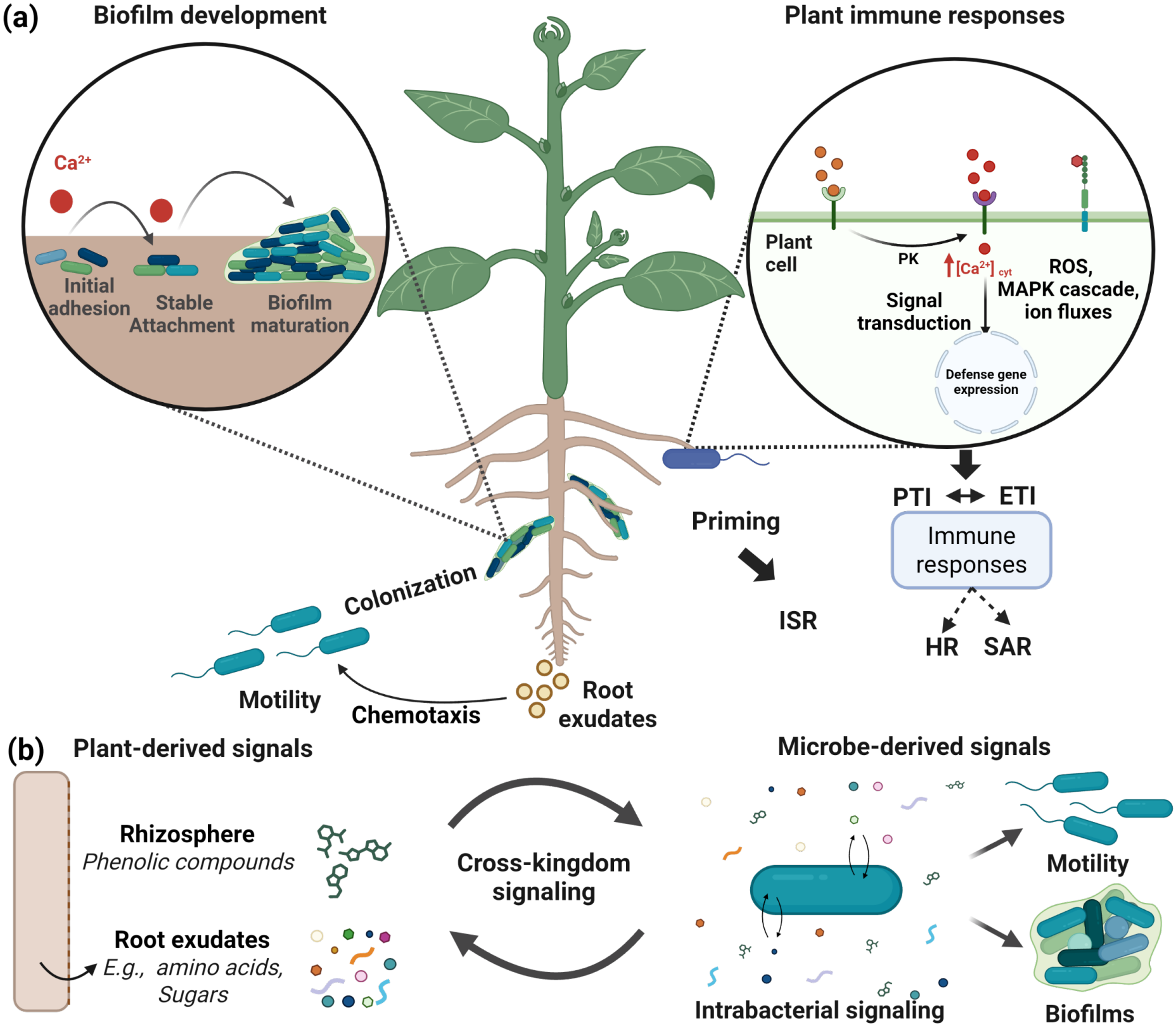
Bidirectional signaling and signal integration at the plant-microbe interface. (a) Plant-derived cues influence microbial motility, attachment, colonization and biofilm development. Microorganisms reciprocally provide MAMPs, effectors, quorum-sensing molecules, hormone-like compounds, volatile metabolites, extracellular polymeric substances (EPS), and small RNAs that modulate plant immunity, development, and stress responses. (b) Plant- and microbe-derived are integrated through microbial regulatory networks involving c-di-GMP, Ca^2+^, cAMP, and quorum sensing (QS) influencing behavioral transitions, root colonization, and persistence in species-dependent manner. (Created with BioRender.com)

**Table 1.** Key signals involved in plant-microbe communication.

| **Signal** | **Representative signals** | **Functional consequences** | **Ref.** |
|---|---|---|---|
| Primary and secondary metabolites | Sugars, amino acids, organic and fatty acids, flavonoids, coumarins, terpenes, phenolics, strigolactones | Chemotaxis, nutrient supply, recruitment, biofilm initiation, symbiotic signaling | (Matilla & Krell, 2018; Stringlis *et al.*, 2019) |
| VOCs | Plant and microbial VOCs | Contact-independent signaling, microbiome structuring, defense priming, growth modulation | (Bergman *et al.*, 2025) |
| Vesicular and small RNAs | EVs, Proteins, sRNAs, microRNAs | Cargo transport and cross-kingdom gene regulation in selected interactions | (Weiberg *et al.*, 2013; Rutter & Innes, 2017) |
| Phytohormones | SA, JA, ET, Auxins, Cytokinins, Gibberellins, ABA | Immunity, stress responses, root development and colonization | (Pieterse *et al.*, 2012; Carrión *et al.*, 2019) |
| NO and ROS | NO, ROS | Immune and redox signaling, microbial recruitment | (Trapet *et al.*, 2015; Mittler *et al.*, 2022; Guo *et al.*, 2026) |
| MAMPs and effectors | Flagellin, EF-Tu, LPS, PGN, Chitin, microbial effectors | PTI, immune modulation, ETI | (Newman *et al.*, 2013; Ngou *et al.*, 2022) |
| Microbial hormones and hormone-modulating enzymes | IAA, cytokinins, gibberellins, ACC deaminase | Root development, ethylene homeostasis, immunity, and stress tolerance | (Spaepen & Vanderleyden, 2011; Glick, 2012) |
| QS and biofilm-associated regulation | Autoinducers, EPS, eDNA, c-di-GMP | Motility, biofilm formation, colonization, matrix stability | (Miller & Bassler, 2001; Bogino *et al.*, 2013; Vlamakis *et al.*, 2013) |
| Calcium | Ca<sup>2+</sup>, calcium-associated regulatory pathways | Plant stress signaling and species-dependent bacterial motility and biofilm regulation | (Fishman *et al.*, 2018; Luan & Wang, 2021; Keren-Paz *et al.*, 2022) |
| Environmental Sensing and Motility | TCS, histidine kinases, response regulators, σ<sup>D</sup>, DegU, SwrA | Environmental perception, flagellar regulation motility and adaptation. | (Stock *et al.*, 2000; Mukherjee & Kearns, 2014) |
| Symbiotic signaling | Rhizobial Nod factors; AM fungal Myc factors | Compatible symbioses, nitrogen fixation, nutrient acquisition and carbon exchange | (Oldroyd, 2013) |

Abbreviations: ABA, abscisic acid; AHL, acyl-homoserine lactone; AM, arbuscular mycorrhizal; EPS, extracellular polymeric substances; ET, ethylene; JA, jasmonic acid; MAMP, microbe-associated molecular pattern; NO, nitric oxide; PGPR, plant growth-promoting rhizobacteria; QS, quorum sensing; ROS, reactive oxygen species; SA, salicylic acid; TCS, two-component system; VOC, volatile organic compound

## II. Plant-to-microbe communication

### Nutritional signals

Root exudates include nutrients, chemotactic cues, and specialized metabolites influencing microbial recruitment and colonization. Primary metabolites include sugars, amino acids, organic acids, fatty acids, peptides, nucleotides, and vitamins, whose composition varies with plant species, developmental stage, and environmental conditions (Sasse *et al*., 2018). Flavonoids secreted by legumes activate bacterial nodulation (nod) genes contributing to host-range specificity (Oldroyd, 2013; Ruan *et al*., 2026). Coumarins released under iron limitation alter iron availability and can restructure root-associated bacterial communities (Harbort *et al*., 2020).

### Hormonal signals

Plant hormonal status influences root exudate composition by regulating root metabolism, membrane transport, and metabolite biosynthesis (Korenblum *et al*., 2020). Phytohormones such as salicylic acid (SA), jasmonic acid (JA), ethylene (ET), and abscisic acid (ABA) modulate exudation, nutrient allocation, cellular redox status, and defense-associated metabolite production, shaping microbial recruitment and colonization (Carrión *et al*., 2019). These responses are context-dependent: SA-associated pathways are commonly linked to defense against biotrophic pathogens, whereas JA and ET contribute to defense against necrotrophs and induced systemic resistance (ISR) (Pieterse *et al*., 2012). ABA connects water-status signaling with root physiology, indirectly reshaping the rhizosphere microbiome during drought or salinity (Pieterse *et al*., 2012; Sasse *et al*., 2018).

### Reactive oxygen species

Reactive oxygen species (ROS) and nitric oxide (NO) can modify root interface conditions, affecting microbial survival, attachment, and metabolism (Trapet *et al*., 2015; Mittler *et al*., 2022). In plant immunity, perception of microbe-associated molecular patterns (MAMPs) by pattern-recognition receptors (PRRs) activates NADPH oxidases (respiratory burst oxidase homologs, RBOHs) and cell-wall peroxidases, eliciting an extracellular oxidative burst (Lee *et al*., 2020; Mittler *et al*., 2022). High, localized ROS levels contribute to antimicrobial defense, cell-wall cross-linking, and programmed cell death, whereas lower dynamic concentrations act as secondary messengers regulating transcription, phytohormone crosstalk, and systemic defense priming (Mittler *et al*., 2022). ROS also mediate redox-based post-translational modifications (PTMs) through reversible cysteine oxidation, regulating protein interactions (Liu & Liao, 2025). For example, nuclear ROS accumulation in roots triggers redox-dependent multimerization of the auxin repressor IAA3, facilitating interactions with Topless co-repressors to shape root adaptive responses in an RBOH-dependent manner (Roy *et al*., 2025).

## III. Microbe-to-plant signaling

### MAMPs

Plants perceive MAMPs, including the bacterial flagellin-derived peptide flg22, elongation factor Tu-derived elf18, lipopolysaccharides (LPS), peptidoglycan (PGN), and fungal chitin fragments through PRRs such as FLS2, EFR, CERK1, and LYM-family receptors, often recruiting Somatic Embryogenesis Receptor Kinase (SERK) co-receptors such as BAK1. Pattern-triggered immunity (PTI) involves Ca^2+^ influx, ROS production, MAP kinase activation, transcriptional reprogramming, and cell-wall reinforcement (Chinchilla *et al*., 2007). Because beneficial and pathogenic microorganisms share MAMPs, immune outcomes depend on effectors, specialized metabolites, hormonal crosstalk, and physiological status (Pieterse *et al*., 2012; Ngou *et al*., 2022).

### Effectors

Microbial effectors target immune and metabolic regulators, promoting susceptibility or activating effector-triggered immunity (ETI) upon intracellular recognition (Ngou *et al*., 2022). *Pseudomonas syringae* effectors HopM1 and AvrE1 suppress chloroplastic ROS (cROS) (Roussin-Léveillée *et al*., 2025) and SA-dependent immunity, facilitating virulence and water-soaking. Conversely, plant-derived ROS can act as microbial cues triggering chemotaxis in *Pseudomonas anguilliseptica* (Guo *et al*., 2026) or induce auxin production in *Bacillus velezensis* promoting colonization (Tzipilevich *et al*., 2021).

### Microbial phytohormones

Microbial indole-3-acetic acid (IAA) modulates lateral root and root hair development dose-dependently (Spaepen & Vanderleyden, 2011; Sukumar *et al*., 2013). Cytokinin- and gibberellin-like molecules influence development and source-sink relationships (Spaepen & Vanderleyden, 2011). Microbial 1-aminocyclopropane-1-carboxylate (ACC) deaminase can reduce stress-induced ethylene production (Glick, 2012), while beneficial microorganisms prime JA- and ET-associated ISR or modulate ABA-dependent stress tolerance (Pieterse *et al*., 2012; Carrión *et al*., 2019).

### VOCs and diffusible metabolites

Microbial volatile organic compounds (mVOCs) mediate contact-independent plant-microbe interactions. Compounds such as acetoin and 2,3-butanediol, produced by specific *Bacillus* and *Pseudomonas* strains, have been associated with growth promotion, defense priming, and changes in plant hormone signaling. Other microbial volatiles can affect root development, nutrient acquisition, and microbial community composition. Their effects depend on compound identity, concentration, environmental conditions, and host genotype (Bergman *et al*., 2025).

### Quorum sensing molecules

Quorum sensing (QS) coordinates microbial motility, biofilm formation, metabolism, competence, and virulence. QS signals include N-acyl-homoserine lactones (AHLs), diffusible signal factors (DSF), autoinducing oligopeptides and autoinducer-2 (AI-2). AHLs and other microbial autoinducers can modify root architecture, defense gene expression, and systemic resistance (Miller & Bassler, 2001; Venturi & Keel, 2016).

### Small RNAs and extracellular vesicles

Plant-derived extracellular vesicles (EVs) carry proteins, lipids, metabolites, and regulatory RNAs. Cross-kingdom RNA transfer has been implicated particularly in fungal pathosystems, but its functional significance in beneficial associations remains less established (Weiberg *et al*., 2013; Rutter & Innes, 2017).

## IV. Microbial integration and behavioral transitions

### Chemotaxis and motility

Flagellar motility is controlled by hierarchical transcriptional programs involving taxon-specific master regulators and structural gene clusters (Mukherjee & Kearns, 2014). Environmental constraints, including nutrient limitation, oxidative stress, surface contact, and host-derived metabolites, shift microbial populations toward exploration, attachment, persistence, or dispersal (**Fig. 2a**) (Petrova & Sauer, 2012). Plant growth-promoting rhizobacteria (PGPR) use motility to reach colonization sites and outcompete pathogens. They also produce bioactive metabolites (*e.g.,* lipopeptides), and prime systemic plant immunity (Lugtenberg & Kamilova, 2009).

**Figure 2.**
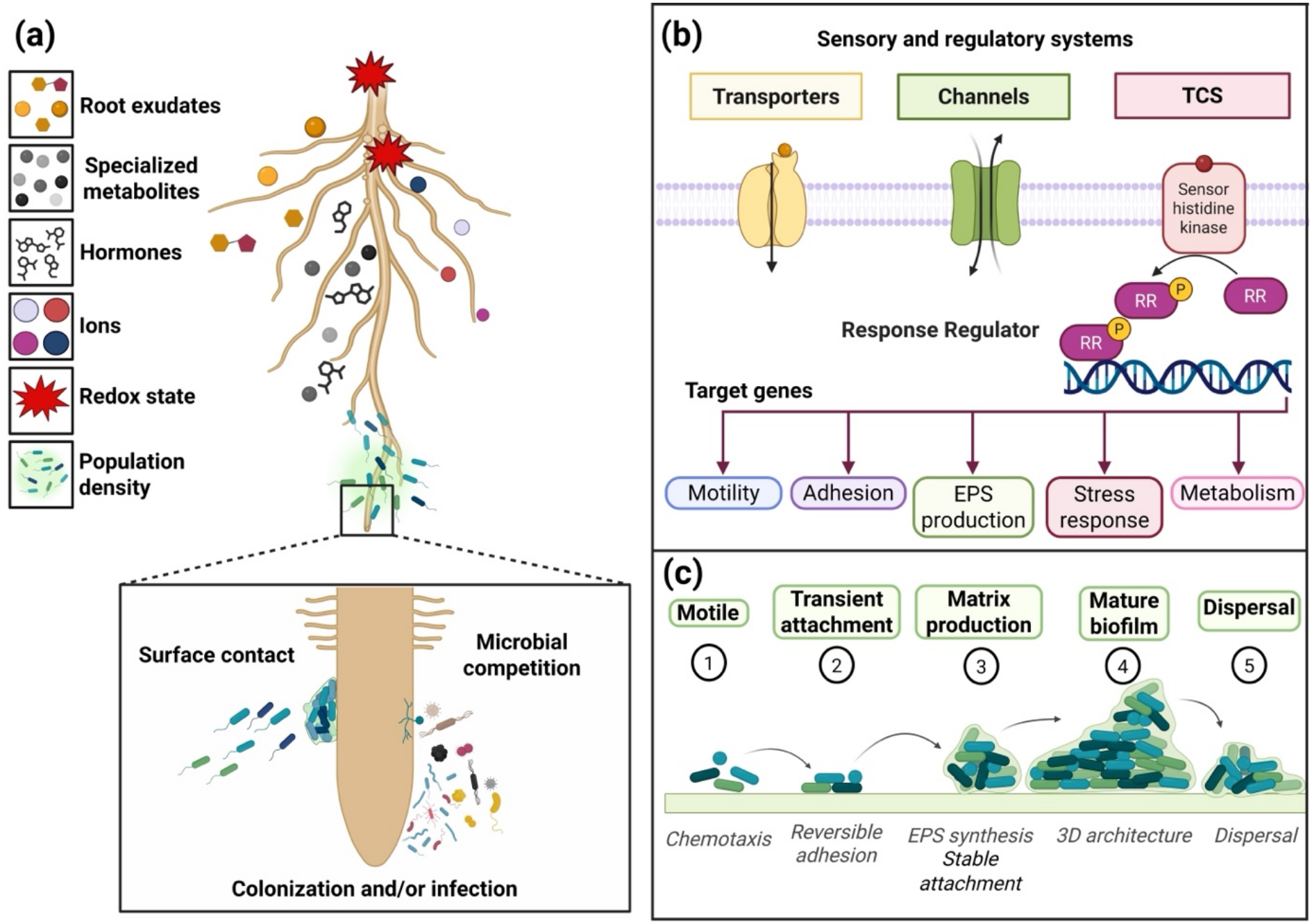
Environmental inputs and regulatory networks controlling bacterial behavioral transitions during plant association. (a) Environmental and host-derived cues, including root exudates, specialized metabolites, hormones, ions, redox conditions, and bacterial population density, influence bacterial physiology, colonization, competition, and interactions with plant immunity. (b) Cues are integrated through sensory and regulatory systems, including chemoreceptors; two-component systems (TCS), quorum-sensing (QS) receptors; c-di-GMP- and cAMP-dependent pathways, calcium-dependent regulation, and alternative sigma factors. Representative TCS include PhoP/PhoQ system in *Pectobacterium versatile* and the CvsSR system in *Pseudomonas syringae*. (c) Signal integration regulates behavioral transitions between motility, surface attachment, matrix production, biofilm formation, and dispersal. These transitions depend on bacterial species and environmental context. (Created with BioRender.com)

### Motile-to-sessile switching

At high population density, selected bacteria reduce motility and increase matrix production, favoring persistent root colonization (Ramey *et al*., 2004; Lugtenberg & Kamilova, 2009). Motile-to-sessile transitions are controlled by organism-specific regulatory networks (**Fig. 1b and 2b**) (Miller & Bassler, 2001; Shrout *et al*., 2006). In *B. subtilis*, these include Spo0A-, SinR-, and SlrR-associated developmental regulation, whereas cyclic di-GMP plays a prominent role in lifestyle regulation in many other bacterial species (**Fig. 2b**) (Vlamakis *et al*., 2013). QS can also promote dispersal or virulence depending on nutrient status, surface contact, host-derived cues, and strain-specific regulatory networks (Miller & Bassler, 2001; Shrout *et al*., 2006).

### Biofilm matrix development and persistence

Following reversible attachment, microbial populations can upregulate matrix production, repress flagellar activity, reorganize metabolism, and generate spatially heterogeneous communities (**Fig. 2c**). However, hyper-adhesion can limit dispersal, constrain resource exchange, or contribute to pathogenic colonization. In *B. subtilis*, exopolysaccharides, TasA, TapA, and BslA support matrix architecture, cohesion, and stress protection (Vlamakis *et al*., 2013; Mukherjee & Kearns, 2014).

### Shoot-Root Communication under Stress

Long-distance calcium, ROS, and electrical signaling contributes to systemic plant stress responses (Choi *et al*., 2014; Mittler *et al*., 2022). ROS interact with calcium and electrical signaling to propagate defense responses, and regulate phytohormone crosstalk (Mittler *et al*., 2022; Cao *et al*., 2024). These signals coordinate stomatal closure, root architecture, nutrient allocation, defense activation, and root exudation subsequently reshaping rhizosphere microbial communities (Korenblum *et al*., 2020). Such systemic responses may underlie the proposed “cry-for-help” hypothesis, in which stressed plants modify their root environment to recruit beneficial microorganisms (Carrión *et al*., 2019).

## V. Calcium as a potential cross-kingdom signaling integrator

While plant calcium signaling is well characterized, bacterial calcium-dependent regulation remains less understood and species-dependent. Extracellular calcium may provide an environmental cue, while intracellular calcium dynamics contribute to distinct regulatory responses.

### Calcium signaling in plants

In plants, environmental stimuli generate cytosolic and nuclear Ca^2+^ signatures differing in amplitude, frequency, duration, and localization. Calcium-permeable channels, including cyclic nucleotide-gated channels (CNGCs), glutamate receptor-like channels (GLRs), mechanosensitive channels of the OSCA and MCA families, together with Ca^2+^-ATPases and Ca^2+^/H^+^ exchangers, shape these signatures. Operating in concert with ROS, NO, electrical signals, and phytohormones, calcium signatures are decoded by calmodulins (CaMs), calmodulin-like proteins (CMLs), calcium-dependent protein kinases (CDPKs/CPKs), and calcineurin B-like (CBL) proteins paired with their interacting protein kinases (CIPKs), regulating transcriptional, metabolic, and defensive responses (Luan & Wang, 2021; Sun *et al*., 2026).

### Calcium-dependent regulation in bacteria

In *Bacillus subtilis*, calcium contributes to biofilm development and biomineralization and surfactin-dependent colony expansion (Dominguez, 2004; Keren-Paz *et al*., 2022). However, calcium accumulation, CaCO_3_ formation, and free-Ca^2+^ signaling represent distinct phenomena. Unlike *Pseudomonas aeruginosa*, where calcium signaling integrates into biofilm regulatory pathways (Hull *et al*., 2026), direct causal links between calcium signaling and motile-to-sessile switching remain unestablished in *B. subtilis*.

### Organism-specific interpretation of extracellular calcium

In *Pseudomonas syringae pv. tomato* DC3000, the Ca^2+^-responsive CvsSR two-component system (TCS) regulates biofilm formation, swarming, cellulose production, AlgU activity, and type III secretion (T3SS) (Fishman *et al*., 2018). Apoplastic calcium therefore represents an environmental cue rather than an established indicator of plant immunity. In *Xylella fastidiosa*, calcium influences biofilm formation, twitching motility, type IV pilus regulation and natural transformation (Chen & De La Fuente, 2020). In *Pectobacterium versatile*, low calcium and magnesium concentrations favor PhoP/PhoQ-dependent expression of selected plant-cell-wall degrading enzymes, whereas higher divalent cation concentrations reduce PhoP-dependent transcriptional activation (Kravchenko *et al*., 2021). Ca^2+^ is therefore a conserved physicochemical input with species-, concentration-, compartment-, and environment-dependent regulatory consequences, rather than a universal microbial messenger.

### Coupled calcium responses at the plant-microbe interface

MAMP recognition by PRRs, such as FLS2 and EFR, induces cytosolic Ca^2+^ influx through RLCK-mediated channel activation (*e.g.*, CNGC2/CNGC4, and OSCA1.3), whereas NLR-mediated immunity can involve Ca^2+^-permeable resistosomes (Chinchilla *et al*., 2007; Newman *et al*., 2013; Sun *et al*., 2026). Symbiotic signaling induces nuclear and perinuclear oscillations involving DMI1/POLLUX and CNGCs, decoded by calcium- and calmodulin-dependent protein kinases (CCaMK/DMI3) (Oldroyd, 2013). Direct coupling between plant and microbial calcium dynamics remains unestablished. We predict that perturbing calcium signaling in either partner will modify the will physiological responses in the other.

## VI. Stress-induced microbiome recruitment and cross-kingdom feedback

Redox regulation may link plant nutritional stress to microbial recruitment. Nutrient limitation can modify plant metabolism, ROS production, and root exudation, altering the rhizosphere environment. Phenolics and coumarins may influence nutrient availability and microbial responses. Whether these changes selectively recruit microorganisms with beneficial stress-adaptive functions requires experimental validation. (Guo *et al*., 2026) demonstrated reduced enrichment of *Pseudomonas anguilliseptica* in the rhizosphere of rbohD mutants compared with wild-type plants. Conversely, elevated rhizosphere ROS levels induced by pathogen pretreatment (*e.g.*, Dickeya solani) or disruption of ROS-scavenging enzymes (apx1 and cat2 mutants) promote *P. anguilliseptica* recruitment. *In situ* microfluidic assays revealed direct chemotaxis toward nanomolar concentrations of hydrogen peroxide (≤500 nM) accompanied by upregulation of motility- and chemotaxis-related genes, with recruitment contributing to disease suppression. These observations raise the question of whether nutritional stress, microbial perception, and plant-derived cues converge on transcriptional programs relevant to reciprocal plant-microbe responses.

## VII. Transcriptomic signatures relevant to bidirectional plant-microbe signaling

To address this question, we independently analyzed four publicly available RNA-seq datasets, comparing biological-processes associated with nutritional stress, environmental stress, microbial viability, and plant-derived cues (**Fig. 3**). <u>GSE87336</u>, examined phosphate-dependent *A. thaliana* responses to the bacterial elicitor flg22 (Castrillo *et al*., 2017); <u>GSE226559</u>, characterized environmental stress responses in *B. subtilis* (Smith *et al.,* 2023, GEO dataset); <u>GSE156425</u>, assessed microbial presence and viability effects on plant responses to flg22 (Teixeira *et al*., 2021); and <u>GSE263744</u>, examined *B. subtilis* NCIB 3610 responses to root secretions and root association (Gilhar *et al*., 2024).

**Figure 3.**
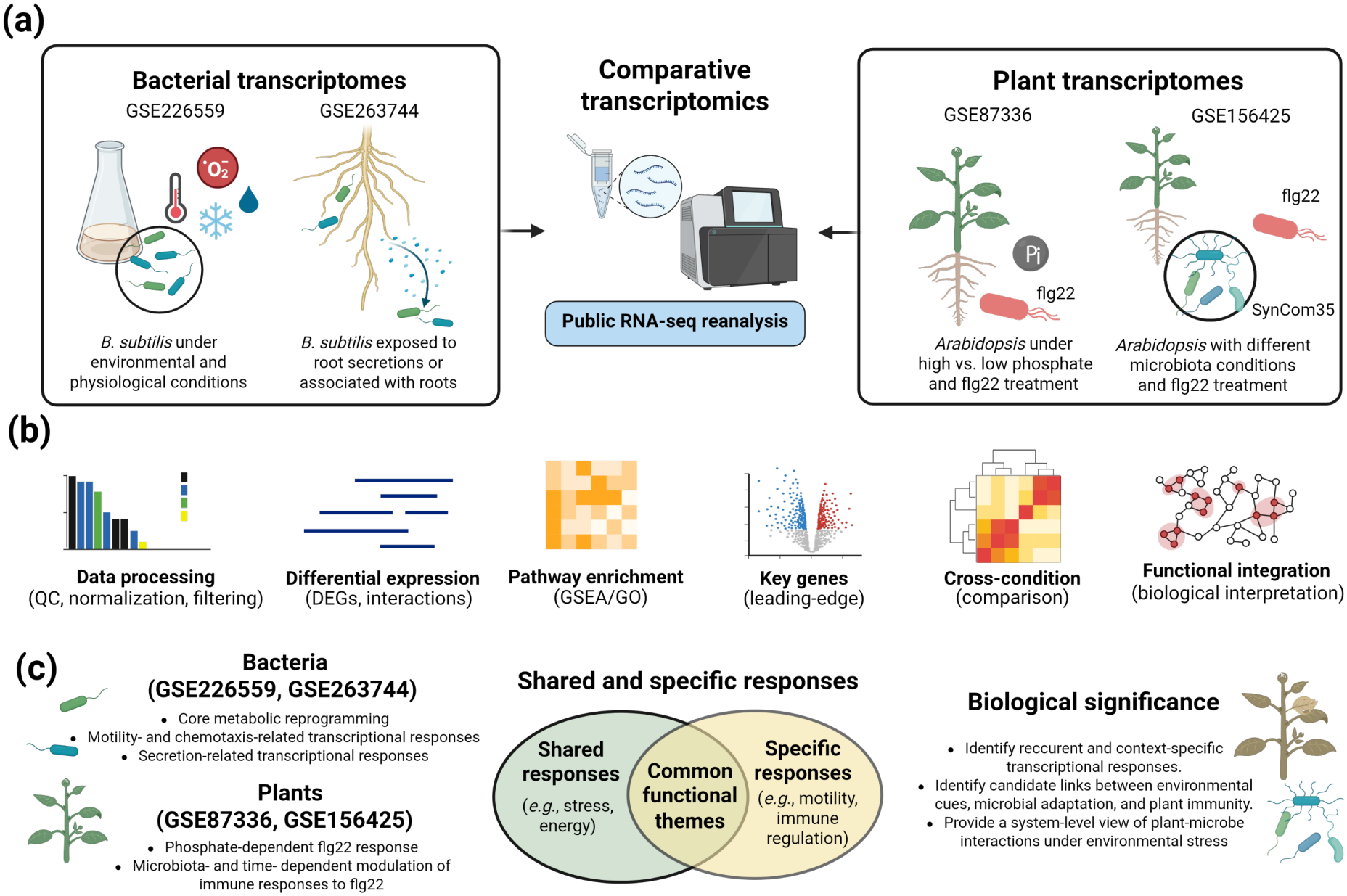
Comparative transcriptomic framework for investigating context-dependent plants and bacteria responses. (a) Four public RNA-seq datasets were independently reanalyzed: phosphate-dependent *Arabidopsis thaliana* responses to flg22 (GSE87336); *Bacillus subtilis* strain 168 responses to environmental and physiological conditions (GSE226559); microbiota-dependent plant responses to flg22 (GSE156425); and *B. subtilis* NCIB 3610 responses to root secretions and root association (GSE263744). (b) Dataset-specific differential-expression analysis, interaction contrasts, functional enrichment, and gene-level examination identified recurrent and context-dependent transcriptional responses. (c) Comparative analyses identify candidate processes relevant to plant-microbe communication without establishing direct bidirectional signal exchange. (Created with BioRender.com)

### Phosphate availability modifies the Arabidopsis transcriptional response to flg22

Under low phosphate (LowP), 2,369 genes were differentially expressed relative to high phosphate (HighP) under mock conditions (adjusted P < 0.05). Ranked gene set enrichment analysis (GSEA) identified positive enrichment of the cellular response to phosphate starvation (normalized enrichment score [NES]= +2.60, FDR < 0.001) and negative enrichment of flavonoid metabolism (FDR =0.0061) and iron ion homeostasis (FDR = 0.0033) (**Fig. 4a**).

**Figure 4.**
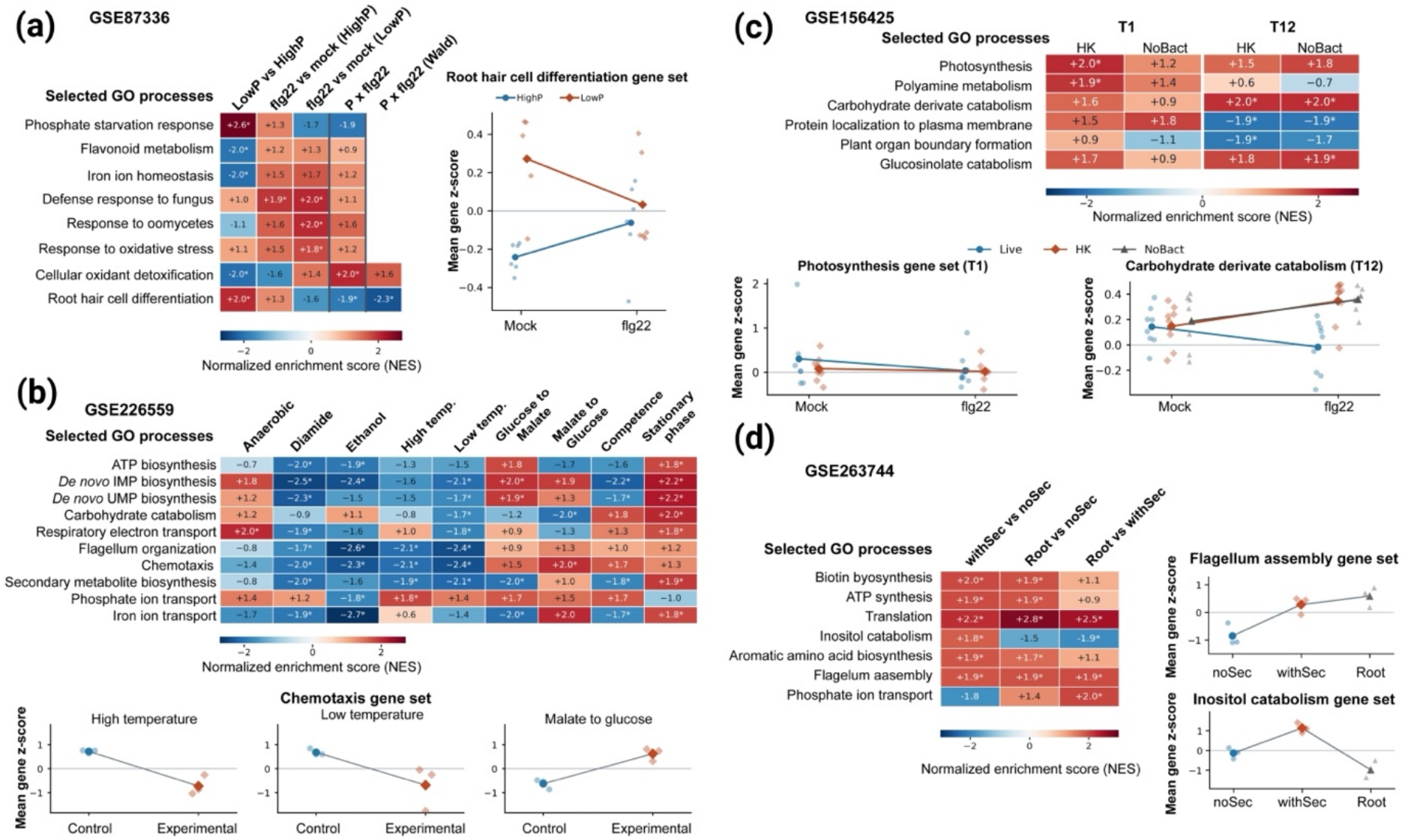
Comparative transcriptomic responses relevant to plant-bacteria signaling. Heatmaps show normalized enrichment scores (NES) for selected Gene Ontology biological processes. Asterisks indicate GSEA FDR < 0.05 within each contrast. In the gene-set plots, faint symbols show individual biological replicates, and connected symbols show group means. (a) Phosphate-dependent flg22 responses in *Arabidopsis thaliana* seedlings (GSE87336): LowP versus HighP under mock conditions, flg22 versus mock at each phosphate level, and the phosphate × flg22 interaction (LowP minus HighP flg22 effects). Wald denotes alternative interaction ranking; blank cells indicate omitted results. Right, root hair cell differentiation gene set. (b) *B. subtilis* 168 responses across nine conditions (GSE226559), with positive NES indicating enrichment toward each experimental condition relative to its matched control. Bottom, chemotaxis gene-set expression at high and low temperatures and during the malate-to-glucose transition. (c) Microbiota-dependent flg22 responses in *A. thaliana* roots (GSE156425). Interactions compare flg22 effects with heat-killed SynCom35 (HK) or without bacteria (NoBact) against living SynCom35 (Live), at days 1 (T1) and 12 (T12). Bottom, photosynthesis at T1 and carbohydrate derivative catabolism at T12. (d) *B. subtilis* NCIB 3610 responses to root secretions and root association (GSE263744): withSec versus noSec, Root versus noSec, and Root versus withSec. Positive NES favors the first condition named. Right, flagellum-assembly and inositol-catabolism gene sets across noSec, withSec and Root (three replicates each), standardized across the nine displayed samples.

Flg22 elicited 169 and 697 differentially expressed genes (DEGs) under HighP and LowP, respectively. Defense response to fungus was positively enriched under both conditions, whereas response to oomycetes and oxidative stress were positively enriched under lowP(FDR = 0.028 for oxidative stress) (**Fig. 4a**). Eleven genes showed a significant phosphate x flg22 interaction (LowP minus HighP flg22 effects) (adjusted P < 0.05). Root hair cell differentiation was negatively enriched using both log_2_ fold-change (NES = −1.90, FDR = 0.038) and signed Wald-statistic ranking (NES = −2.34, FDR < 0.001). Among 52 leading-edge genes, median flg22 log_2_ fold-change estimates were +0.14 under HighP and −0.35 under LowP. Sample-level analysis supported this interaction (adjusted P = 0.049 across two selected sets). Cellular oxidant detoxification showed positive enrichment using fold-change ranking (NES = +2.03, FDR = 0.017), but weaker support from Wald ranking (FDR = 0.275) and sample-level analysis (P = 0.417) (**Fig. 4a; Table S1**).

These whole-seedling profiles provide a basis for testing how phosphate availability shapes root hair development and redox regulation after flg22 perception, and whether these processes influence bacterial responses.

### Environmental conditions reprogram bacterial metabolism

In GSE226559, *B. subtilis* exhibited condition-specific responses ranging from 95 to 2,049 DEGs (adjusted P < 0.05, absolute log_2_ fold change > 1). Despite this variation, comparative GSEA identified recurrent functional modules involving ATP and energy metabolism, nucleotide biosynthesis, carbon utilization, and nutrient and ion transport (**Fig. 4b**).

ATP biosynthesis and proton-motive-force-driven ATP synthesis were negatively enriched following diamide and ethanol treatment and positively enriched in stationary phase. Respiratory electron transport was positively enriched under anaerobic conditions. Similarly, *de novo* IMP and UMP biosynthesis were negatively enriched during competence, diamide treatment, and low temperature, but positively enriched following glucose-to-malate transition and in stationary phase. Conversely, malate-to-glucose transition negatively enriched carbohydrate transport and catabolism, illustrating context-dependent metabolic reprogramming (**Fig. 4b**).

### Environmental conditions remodel bacterial interaction-associated functions

High- and low-temperature stress negatively enriched flagellum organization, flagellum-dependent motility, and chemotaxis, sharing 17 and 15 leading-edge genes for flagellum organization and chemotaxis, respectively. Expression of *hag*, *cheA, cheY,* and *sigD* decreased at both temperatures (**Table S2B**). Diamide and ethanol similarly negatively enriched flagellum organization and chemotaxis, whereas malate-to-glucose transition positively enriched chemotaxis (**Fig. 4b; Table S2A**).

Protein secretion was negatively enriched at both temperatures and positively enriched in stationary phase. Leading-edge genes distinguished flagellar export components (*flhA, flhB*, *fliP*, *fliQ*, and *fliI*) from competence-associated genes (*comEA, comGB*, and *comGD*), with only the latter contributing in stationary phase (**Tables S2A and S2B**). These responses indicate changes in motility- and competence-associated machinery rather than demonstrating altered secretion of signaling molecules.

Secondary metabolite biosynthesis was negatively enriched at both temperatures and positively enriched in stationary phase, with condition-specific contributions from *pps*, *dhb, srf*, and *sunS* genes (**Tables S2A and S2B**). Matrix-associated genes also responded differently: *epsA* and *sipW* increased at low temperature, whereas *epsA, epsE, sipW,* and *tasA* decreased at high temperature and under anaerobic conditions (**Table S2B**). Moreover, phosphate ion transport was positively enriched at high temperature and negatively enriched following ethanol treatment, while iron ion transport showed negative enrichment in several conditions and positive enrichment in stationary phase **(Fig. 4b).**

These plant-free experiments identify stress-responsive bacterial functions potentially relevant to host sensing, colonization, competition, and extracellular modification, although their physiological consequences require experimental validation.

### Microbial presence and viability shape the plant transcriptome

In GSE156425, PCA identified timepoint and microbial context as major sources of transcriptional variation. Under mock conditions, bacteria-free (NoBact) versus living SynCom35 comparisons identified 1,004 DEGs at day 1 (T1) and 3,633 at day 12 (T12), whereas heat-killed versus living SynCom35 identified 956 and 3,522 DEGs, respectively (adjusted P < 0.05). At T1, both comparisons showed positively enrichment of amino acid catabolism and negative enrichment of glycolysis and nucleotide catabolism. Heat-killed versus living SynCom35 additionally showed negative enrichment of photosynthesis (NES = −2.06, FDR = 0.0018; **Table S3**) and positive enrichment of auxin metabolism (NES = +1.91, FDR = 0.022). At T12, both comparisons positively enriched detoxification and negatively enriched the endoplasmic reticulum unfolded protein response. Cellular response to ROS was positively enriched with heat-killed SynCom35 (HK) (NES = +1.93, FDR = 0.044), whereas innate immunity and systemic acquired resistance were positively enriched in the NoBact versus living SynCom35 comparison.

### Microbial context modifies flg22 responses

Flg22 elicited 486 and 59 DEGs with living SynCom35 at T1 and T12, respectively, compared with 530 and 1,325 with heat-killed SynCom35 and 526 and 1,008 under NoBact, respectively. At T1, living SynCom35-associated plants showed negative enrichment of photosynthesis (NES = −1.88, FDR = 0.044; **Table S3**) and positive enrichment of defense response to bacterium (NES = +1.90, FDR = 0.045), with *FLS2* among the leading-edge genes.

At T1, the heat-killed SynCom35 × flg22 interaction showed positive enrichment of photosynthesis relative to living SynCom35 (NES = +2.01, FDR = 0.011) (**Fig. 4c**). Contributing genes included *GPT2*, *LHCB1.4*, *CA1*, and *FRO7*. Estimated flg22 effects for *GPT2* were −2.75 with living SynCom35 and +0.66 with heat-killed SynCom35 (log₂ fold change). No individual interaction gene reached significance at T1. Across three photosynthesis-related contrasts, 72 unique leading-edge genes were identified, including 28 shared genes (**Table S3**), supporting a microbiota-dependent photosynthesis-related transcriptional signature in roots.

At T12, for heat-killed and NoBact interactions with flg22 identified 752 and 557 significant genes, respectively. Of the 752 genes in the heat-killed interaction, 620 had estimated flg22 effects of opposite sign under living and heat-killed SynCom35. The two interactions shared 363 significant genes with the same direction of interaction effect. Both interactions showed positive enrichment of carbohydrate derivative catabolism and negative enrichment of “protein localization to the plasma membrane” (**Fig. 4c**). Chitinase-family genes and *CAD1/ PCS1* contributed to carbohydrate catabolism, whereas *LLG3, PICALM5a,* and *PICALM5b* contributed to membrane localization enrichment. NoBact additionally positively enriched glucosinolate catabolism, including *TGG1*, *TGG2* and *ESM1*.

A joint temporal model identified 90 and 52 genes showing time-dependent interactions in heat-killed and NoBact comparisons, respectively, including 40 shared genes. No biological process passed FDR < 0.05. Thus, microbial context modifies basal and flg22-associated transcriptional responses, with time-dependent interaction effects supported at the gene level. Heat killing may alter microbial cues independently of viability.

### Root secretions and root association shape bacterial transcriptional responses

In GSE263744, exposure of *B. subtilis* NCIB 3610 to root secretions (withSec versus unexposed control, noSec) identified 1,616 DEGs (adjusted P < 0.05), including 1,363 with an absolute log₂ fold change > 1. Translation, biotin biosynthesis, proton-motive-force-driven ATP synthesis, inositol catabolism, aromatic amino acid biosynthesis and bacterial-type flagellum assembly were positively enriched (**Fig. 4d**; **Table S4**). Flagellar gene expressions (*flhB*, *flhA*, *fliR*, *fliQ*, *fliS*, *fliI*) increased, although chemotaxis and bacterial flagellum-dependent motility were not significantly enriched. Individual responses differed: *cheA* and *cheY* increased, whereas *motA* and *motB* decreased. Matrix-associated genes (*epsA*, *epsE*, *sipW*, *tasA* and *bslA*) and selected specialized-metabolism genes (*srf*, *pps* and *dhb*) showed increased expression (**Table S4**).

Root-associated bacteria (Root) showed 1,917 DEGs relative to the unexposed controls, sharing 1,271 significant genes with secretion-exposed bacteria, including 1,255 with concordant responses. Nevertheless, the direct comparison identified 630 DEGs. Translation and flagellum assembly were positively enriched in both comparisons with noSec and in Root versus withSec, whereas inositol catabolism was negatively enriched in Root versus withSec. Phosphate ion transport was positively enriched in Root versus withSec, but its negative enrichment in withSec versus noSec did not reach significance in ranked GSEA (**Fig. 4d**; **Table S4**). Comparisons sharing noSec do not constitute independent replication. Root secretions therefore partially reproduce the transcriptional response associated with roots.

Comparison with GSE226559 identified contrasting responses within related bacterial functional processes (**Fig. 5; Table S4**). Flagellum assembly, ATP synthesis, translation, and inositol catabolism were positively enriched following secretion exposure but negatively enriched under selected environmental stresses. These comparisons identify shared functional targets but do not establish conserved regulatory mechanisms.

**Figure 5.**
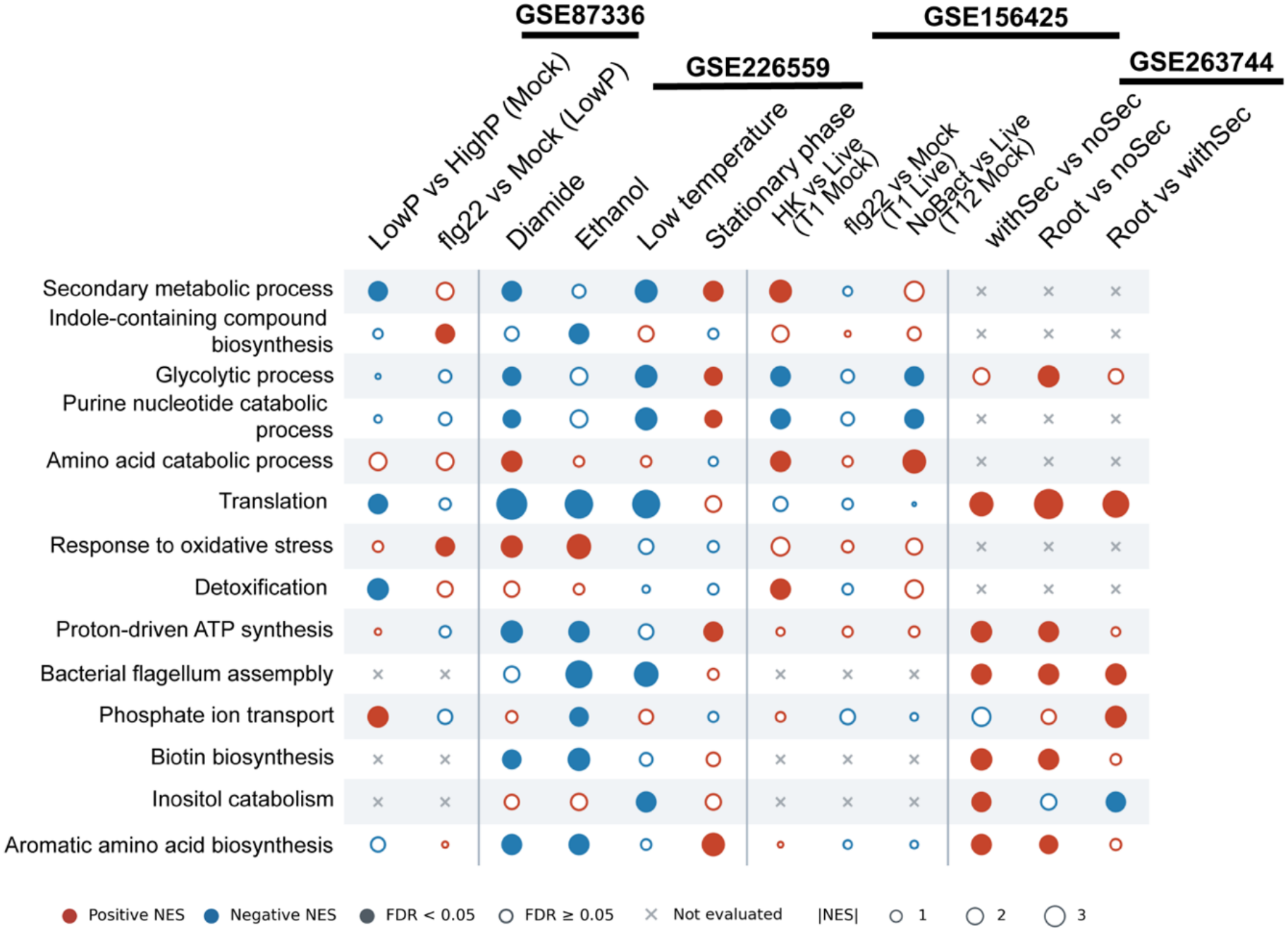
Recurrent and contrasting plant and bacterial transcriptional responses relevant to bidirectional signaling. The dot plot shows normalized enrichment scores (NES) for 14 selected GO biological processes across 12 contrasts from GSE87336, GSE226559, GSE156425 and GSE263744. Red and blue indicate positive and negative NES, respectively, and circle size represents |NES|. Filled circles indicate GSEA FDR < 0.05 within the corresponding contrast, open circles indicate evaluated nonsignificant sets, and gray crosses indicate terms not evaluated in the corresponding gene-set collection. In GSE226559, each experimental condition was compared with its matched control. GSE263744 includes withSec versus noSec, Root versus noSec, and Root versus withSec; withSec denotes bacteria exposed to root secretions, Root denotes root-associated bacteria, and noSec denotes the unexposed control. Positive NES favors the first condition named. Comparisons describe functional patterns across study-specific annotations and gene-set memberships; NES magnitudes are not equivalent cross-study effect sizes. HK, heat-killed SynCom35; Live, living SynCom35; NoBact, no bacteria; T1 and T12, days 1 and 12.

### Complementary transcriptional responses across datasets

Across datasets, recurrent and contrasting transcriptional responses identify candidate processes relevant to reciprocal plant-bacteria responses (**Fig. 5**). Differences in strains, experimental designs, and annotation coverage constrain cross-study interpretation, while direct signal exchange and causal coupling remain to be demonstrated.

## VIII. Biosensors for decoding plant-microbe communication

The transcriptional signatures identified above provide candidate pathways for investigating reciprocal plant-microbe signaling. Genetically encoded biosensors enable real-time monitoring of calcium and nutrient dynamics in plant and microbial cells (Sunal *et al*., 2025; Rodriguez & Sadoine, 2026). However, sensor expression, pH sensitivity, cellular localization, and potential effects on cell physiology must be considered (Sadoine *et al*., 2023). Simultaneous monitoring of plant and bacterial Ca^2+^ dynamics could identify temporally associated responses, although temporal correlation alone does not establish signal transfer or causal coupling.

Controlled stress treatments could be applied to plants, bacteria, and co-cultures while monitoring biosensor fluorescence, transcriptional reporter activity, bacterial motility, and root colonization. Simultaneous imaging controlled environmental and genetic perturbations, and independent measurements of extracellular conditions will be required to distinguish genuine reciprocal signaling from parallel responses to shared environmental stimuli.

## IX. Conclusions and perspectives

Plant-microbe communication integrates of metabolic, hormonal, redox, ionic, and nutritional cues linking environmental perception to microbial behavior and plant physiology. Comparative transcriptomics identifies candidate processes for investigating these interactions. Resolving their spatial and temporal dynamics and distinguishing reciprocal reciprocal signaling from parallel adaptive responses, could inform strategies for engineering resilient plant-microbiome interactions.

## Materials and methods

### Transcriptomic datasets and differential-expression analysis

Deposited gene-level count matrices and sample annotations for GSE87336, GSE226559, GSE156425 and GSE263744 were independently analyzed without repeating alignment or quantification or pooling expression matrices. Differential expression used PyDESeq2 0.5.4 (Muzellec *et al*., 2023). Gene-level significance required Benjamini–Hochberg-adjusted Wald-test P < 0.05, with |log₂ fold change| > 1 as a post-testing filter where specified.

For GSE87336, 24 Col-0 whole-seedling samples from two independent experiments provided six biological replicates per phosphate-by-elicitor combination. Filtering at ≥ 0.5 counts per million (CPM) in at least one sample retained 21,468 genes. The design formula was ∼ experiment + phosphate * elicitor. Contrasts tested LowP versus HighP under mock conditions, flg22 versus mock at each phosphate level, and the interaction defined as the LowP flg22 effect minus the HighP flg22 effect. Independent-filtering parameter alpha was 0.10.

For GSE226559, the Salmon-derived matrix contained 4,636 features and 54 samples across nine matched comparisons, each with three biological replicates per condition. Following removal of 92 ERCC features, each comparison was independently fitted using design formula “∼ condition”, retaining features with ≥ 0.5 CPM in three samples. Filtering used unrounded counts, subsequently rounded for model fitting. Contrasts tested experimental conditions versus matched control with independent-filtering alpha = 0.05. Sample-specific effective lengths were unavailable; within-feature comparisons therefore assume sufficiently stable effective lengths.

For GSE156425, the root subseries of GSE156426, 100 selected samples from the 27,206-gene matrix were analyzed separately at T1 and T12 using design formula “∼ experiment + microbiota * treatment”, with living SynCom35 and Mock as reference levels. Filtering at ≥ 0.5 CPM in three samples retained 21,055 and 21,407 genes, respectively. Independent filtering used alpha = 0.05. Contrasts tested basal differences relative to living SynCom35, flg22 effects within each microbial condition, and differences in flg22 effects between microbial conditions.

A joint model (∼ experiment + timepoint * microbiota * treatment) retained 21,848 genes using the same CPM criterion across all samples. Reference levels were e1, T1, living SynCom35 and Mock. Three-way interaction tested difference in microbiota-dependent flg22 responses between T1 and T12.

For GSE263744, the HTSeq matrix contained 4,466 genes and 14 libraries: three each for unexposed (noSec), secretion-exposed (withSec), root-associated (Root) and unexposed descendant (DescContr) bacteria, and two secretion-exposed descendants libraries (DescWithSec). GSM8197771 was absent from the deposited count matrix; its correspondence to the originally excluded outlier could not be confirmed. GSM8197766 had conflicting metadata and was provisionally assigned to DescContr according to its title and description. No additional samples were excluded from the primary analysis. Filtering at ≥ 0.5 CPM in two libraries retained 4,386 genes. All 14 libraries were fitted using design formula “∼ groups”, with independent filtering parameter alpha = 0.05. Primary contrasts were withSec versus noSec, Root versus noSec and Root versus withSec. The initial R DESeq2 analysis was retained as an implementation-sensitivity comparison. Descendant analyses examined alternative assignments or exclusions of the ambiguous sample and exclusion of DescContr_Rep3; their interpretation remained exploratory.

### Functional annotation and gene set enrichment analysis

Ranked GSEA used GSEApy 1.1.10 prerank (Fang *et al*., 2023), including all retained genes with finite signed, unshrunken log_2_ fold-change estimates, irrespective of gene-level significance. Parameters were weighting exponent 1, 1,000 gene-set permutations, seed 20261028 and gene-set sizes of 5-2,000 ranked genes. Significance was defined as native GSEA FDR q < 0.05 within each contrast. Empirical zero estimates were reported as <0.001.

*Arabidopsis* GO biological-process sets used TAIR annotations and the GO-basic release dated 22 July 2025. Associations marked NOT or ND were excluded, IEA annotations were retained, and membership was propagated through is_a and part_of relationships. Strain-168 sets used reviewed UniProt annotations mapped to BSU loci and propagated through the same ontology. The temporal interactions in GSE156425 were analyzed using the same annotation collection and enrichment settings as the timepoint-specific contrasts.

NCIB 3610 annotations were extracted from go_process attributes of the RefSeq GFF for GCF_000186085.1, with annotation dated 21 May 2025 and downloaded on 23 November 2026. Native locus tags linked annotations to the count matrix. Membership was propagated through is_a and part_of relationships using the GO source snapshot dated 22 July 2025, commit d8e211ca14b83b8643ac8b75c5185605699bd97d. This source snapshot differs from the GO-basic release artifact used for the other datasets. Annotation covered 1,209 of 4,386 retained genes (27.6%), and 172 gene sets met the size limits in each primary contrast. A second random seed, 20261029, assessed permutation stability. The initial fgsea analysis using direct annotations was retained as a sensitivity comparison; its adjusted pathway P values were distinguished from native GSEA q values.

### Sensitivity analyses and visualization

For the phosphate × flg22 interaction, GSEA was repeated using signed Wald-statistic rankings. A targeted sample-level analysis used log₂-transformed, median-of-ratios-normalized counts, standardized gene-wise across the 24 samples. Mean standardized expression for each selected set was analyzed using experiment + phosphate * elicitor; the two targeted interaction P values were adjusted together using the Benjamini-Hochberg method. These checks use the same samples and do not constitute independent replication.

For the GSE263744 expression plots, size factors were estimated across all 14 libraries. Log₂-transformed normalized counts were standardized gene-wise across the nine displayed noSec, withSec and Root samples and averaged over all retained members of the flagellum-assembly and inositol-catabolism sets, comprising eight and five genes, respectively. Individual points represent biological replicates and connected symbols represent group means. These plots are descriptive.

Cross-dataset comparisons matched exact GO identifiers and distinguished nonsignificant evaluated sets from terms not evaluated in the corresponding collection. The common enrichment framework retained study-specific designs, annotation coverage and gene-set memberships. Comparisons therefore describe functional patterns rather than pooled statistical tests or equivalent NES effect sizes. Table S4 reports the three primary GSE263744 contrasts, selected leading-edge genes, candidate genes and comparisons with the nine GSE226559 conditions.

## Acknowledgments

This work was supported by a Junior Professorship Chair funded by the French National Research Agency (Agence national de la recherche; ANR), project ANR-24-CPJ1-0014-01, awarded to M.S. V.C.-R. acknowledges support through the BioNiTMe project (PID2024-155439OB-I00) and an A4 postdoctoral contract at the University of Málaga. ChatGPT (OpenAI) was used for language editing assistance, not for scientific ideation.

## Author contributions

Conception, coordination: MS. Writing: LH, TP, JMP, BDT, VCR, MS. Table and Figures: LH, TP, JMP, ARL, AA, VCR, MS. Methodology: CO, VCR, MS. Transcriptomics analyses: ARL, VCR, MS. Funding: VCR, MS

