## Supporting Information for "The Conversation: Bidirectional Signaling Between Plants and Microbes under Environmental Stress"

Affiliations :

[$]Correspondence: vavicaro@uma.es; mayuri.sadoine@insa-lyon.fr

*equal contribution


**Table S1. Table S1. Phosphate-dependent flg22 responses (GSE87336)**

**Table S2. Functional enrichment (S2A) and gene-level transcriptional responses (S2B) of *Bacillus subtilis* under different environmental conditions (GSE226559)**

**Table S3. Day-1 root photosynthesis-related signature (GSE156425)**

**Table S4. Transcriptional responses of *Bacillus subtilis* NCIB 3610 to root secretions and root association (GSE263744).**
